# Long-range motor interactions through conformational domains of the microtubule lattice

**DOI:** 10.64898/2026.12.12.773534

**Authors:** Meredith D. Betterton

## Abstract

When particles interact through a substrate, the interaction length scale at equilibrium is the substrate’s correlation length. Here we consider a nonequilibrium model of motors that walk on a microtubule with tubulin dimers that have two coupled conformations. Motors nucleate domains of the favored conformation, which persist for minutes. Later motors unbind more slowly inside these domains and extend them, so motors interact over microns although the equilibrium correlation length of the lattice is below 10 nm. Motors that cannot step need 3 times the occupancy to switch the lattice. The model reproduces the measured concentration dependence of kinesin-4 motility.

---

Many physical systems feature particle interactions that are mediated by a substrate. Examples include Cooper-paired electrons in a superconductor^1^, diffusion of atoms on the surface of a crystal^2^, and liquid-liquid phase separation in an elastic gel^3,4^. At equilibrium, interactions due to fluctuations of the substrate decay over a correlation length, for example for critical Casimir forces^5–7^ and interactions between membrane inclusions^8^. Active particles can interact at a distance through deformation of a granular medium^9^. Moving particles can also interact through modification of a passive substrate, e.g., microorganisms that interact with their own trails^10^, diffusing particles that deposit long-lived trails^11^, and molecular motors that raise the binding affinity of the filament behind them^12^. However, substrates with internal degrees of freedom behave differently because substrate dynamics can grow, shrink, or erase the change after the particle has left. For example, a substrate of coupled bistable units forms domains that can act as a memory^13–17^. An open question is whether active particles that both move and change the substrate’s internal state can interact over distances much longer than the correlation length.

A useful physical example to study this question is microtubules as the material substrate and motor proteins as active particles. A microtubule is a biopolymer composed of tubulin dimers ~ 8 nm long. Microtubules typically have 13 parallel lanes called protofilaments and can be microns to tens of microns long. Individual tubulin subunits in the lattice have at least two different conformations, called compacted (associated with GDP-tubulin, ≈ 8.15 nm long) and expanded (associated with GTP-tubulin, ≈8.38 nm, a ≈3% increase)^18–30^. Binding of proteins and small-molecule drugs to tubulin is both dependent on and can alter this conformation^31–49^. Therefore particles that bind to tubulin can have feedback with the lattice state. This suggests that previously proposed conformational spread^15,16^ may be possible in microtubules.

Consistent with this idea, binding of kinesin-1 motor proteins is cooperative and can expand GDP microtubules at less than full occupancy^33,50–52^. Beads carrying kinesin 1 raise the binding rate of later beads over microns^53,54^. This cooperativity can cause binding cascades, in which some microtubules in the same chamber are bound by many motors but others are unbound^33^. Our work found that the run length, lifetime, and velocity of single kinesin-4 motors change with concentration^55^, at low concentrations where motors are typically *>* 1 *µ*m apart, much farther than their ~ 16 nm size. A phenomenological model of these data required an interaction range of about 8 *µ*m between motors^55^.

These results suggest a physical picture in which tubulin dimers have two states and coupling to neighbors (fig. 1A). Since protein binding can induce tubulin state change, motors could nucleate domains of the preferred lattice state while also moving along the filament. Here we develop a model of this coupling and ask how active particle movement and interactions via the lattice tune their collective behavior.

**FIG 1.**
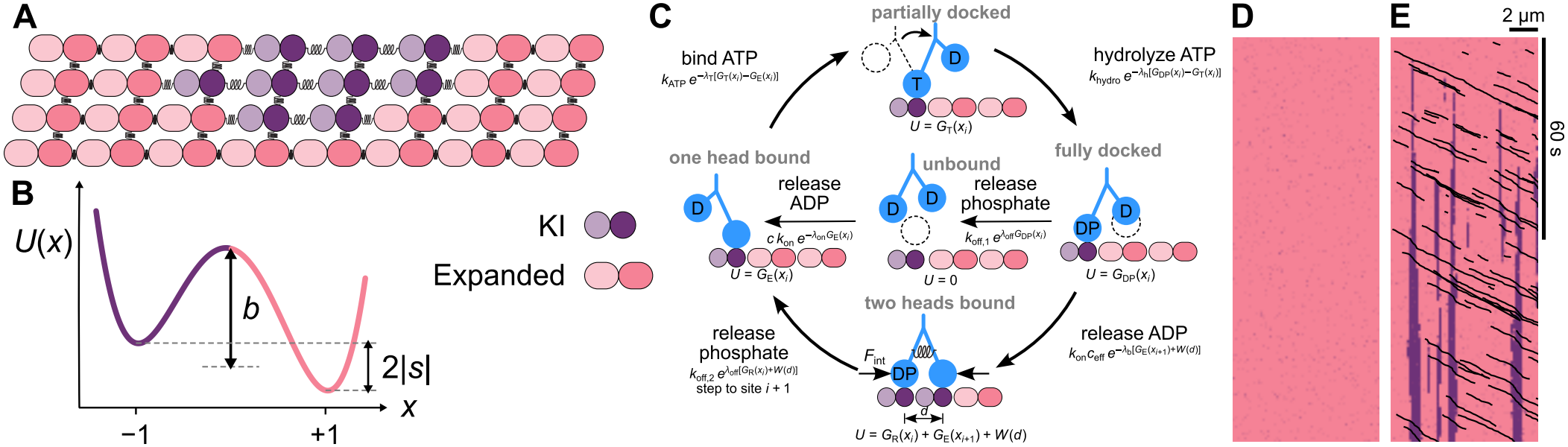
Model schematic and motor-induced lattice switching. (A) Schematic of microtubule lattice of coupled dimers. KI, kinesin intermediate (purple); expanded (pink). (B) Dimer conformational potential. (C) Schematic of motor mechanochemical cycle model. (D, E) Simulated kymographs of coupled lattice model, using *b* = 3, *s* = −0.002, *k*_lon_ = 0.4, and *k*_lat_ = 1.6. (D) Simulation with no motors. (E) Simulation with motors at average occupancy 4 *×* 10^−4^. Black lines, motor trajectories.

We model each subunit with a conformational coordinate *x* in a double-well potential with minima near *x* = −1 and *x* = 1 that correspond to two conformational states (fig. 1B), where the shorter length tubulin state corresponds to the *x* = −1 well (the kinesin-intermediate state, defined below). We choose

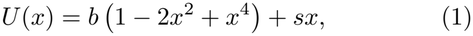

where *b* determines the barrier height and the tilt *s* controls which state is energetically favored. Neighboring dimers in the lattice are coupled by springs giving the lattice energy

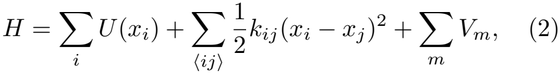

where *k*_*ij*_ is the coupling between neighboring sites *i* and *j*, and *V*_*m*_ is the energy of bound motor *m*, discussed below. The parameters *b, s*, and *k* are in units of *k*_*B*_*T* and the length *x* is dimensionless. We consider separate longitudinal and lateral couplings (*k*_lon_, *k*_lat_). Each subunit undergoes Brownian dynamics

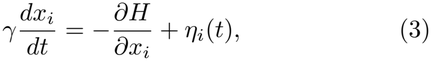

with drag coefficient *γ* and Gaussian white noise, ⟨*η*_*i*_(*t*)*η*_*j*_(*t*′)⟩ = 2*γk*_*B*_*T δ*_*ij*_ *δ*(*t* −*t*′). We model the characteristic 13-protofilament microtubule lattice, a 3-start helix with a seam and open ends (fig. 1A). In the limit of large *b*, each *x*_*i*_≈ *σ*_*i*_ = ± 1, so 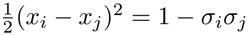 and the lattice energy becomes an Ising model with coupling *J*_*ij*_ = *k*_*ij*_ and field *h* = −*s*. Our dynamic model is thus related to the kinetic Ising model^56^, the Ising chain model of a microtubule^49^, models of bistable tubulin in the microtubule lattice^13,14,57,58^, through-lattice coupling in a model of microtubule catastrophe^59^, and models of conformational spread^15,60^.

We propose that kinesin binding induces a distinct lattice state. Kinesin-1 binding expands the GDP lattice by ≈ 1.5%^33,50^ and shifts an expanded GMPCPP or taxol-stabilized lattice to a smaller intermediate spacing, ≈ 8.32 nm^26,47^. This suggests an intermediate conformation between expanded and compacted which we term the kinesin intermediate (KI) state. For kinesin movement on an expanded microtubule, *x* = −1 corresponds to the KI state and *x* = 1 to the expanded state.

Motors step along one protofilament with the kinesin mechanochemical cycle adapted from previous work^55,61–63^ (fig. 1C). Apart from steric exclusion, motors interact only through the lattice. The binding free energy of each head depends on its nucleotide state *n* and the conformation of its site,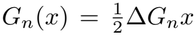. A head with Δ*G*_*n*_ *>* 0 favors the KI state. The energy *V* of a motor is the sum of the energies of its bound heads and its neck linker, modeled as a spring (Appendix A). When unbinding changes the motor energy by Δ*V*, its rate is multiplied by 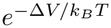, so a motor unbinds and steps more slowly on KI sites than on expanded sites. A bound motor adds the force −*∂V/∂x*_*i*_ to each site *i* it occupies, which biases its sites toward the KI state. We then estimated parameters for microtubules and kinesin motors (Appendix B).

When the tilt favors the expanded state as for a GMPCPP microtubule, the lattice remains expanded in the absence of motors apart from isolated dimers (fig. 1D). The equilibrium correlation length is below one dimer, and the combination of lattice order and tilt means fluctuations are single dimers. With sparse motors at an average occupancy of 4 × 10^−4^ (corresponding to ≈ 1 *µ*m motor spacing), KI domains are nucleated by motors (fig. 1E).

Once a 13-protofilament-wide domain wall forms, moving by one ring switches 13 dimers. To first order in the tilt, the minima of *U* have energies ± *s* and curvatures 8*b* ± 3*s*, so for *s <* 0 the expanded well is lower by 2 | *s* | and stiffer. In the harmonic approximation the free energy of a well is its minimum energy plus 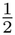 ln *U* ^′′^, so moving the wall by one ring changes the free energy by 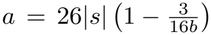. The wall undergoes a random walk with diffusion coefficient *D* and the constant force *a*, so it drifts at speed *v* = *aD* (fig. 2A) in the direction that shrinks the domain. This is related to previous work on fronts in chains of coupled bistable units^64–66^. For the parameters of fig. 1, we measured from simulations *D* = 0.12 rings^2^/hop (Appendix C), where a hop is the mean time for an uncoupled dimer to switch states^67^. For these parameters, the resulting wall speed is ~1.4 nm/s.

**FIG 2.**
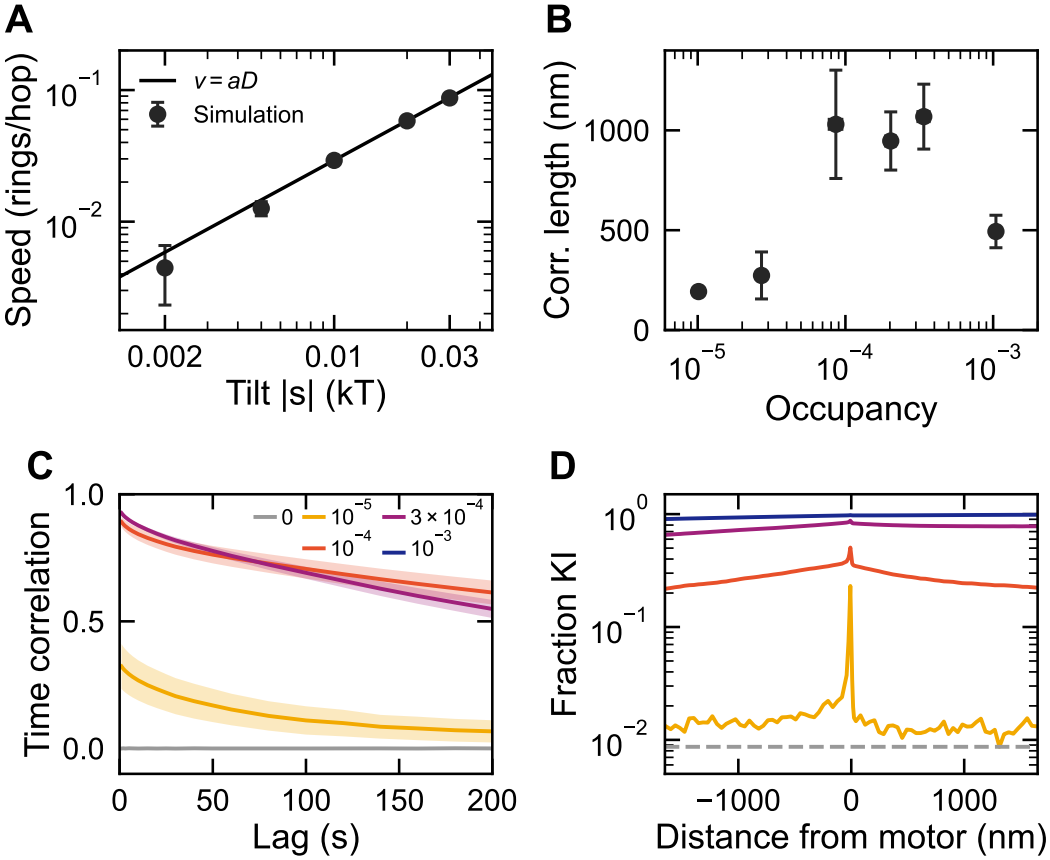
Interaction range. (A) Speed of a domain wall as a function of tilt. (B) Correlation length of the lattice state along the microtubule as a function of motor occupancy. (C) Time correlation of the lattice state. (D) Fraction of sites in the KI state around a bound motor. Labels in (C) and colors in (C) and (D) give the motor occupancy.

In contrast to equilibrium domain-wall movement, each motor that walks out of a domain advances its plus-end wall by 2-3 rings (Appendix C). Thus the plus-end domain wall moves at ~ 4*aD*, while the minus-end wall stays in place on average. With motors, the correlation length of the lattice state reaches about 1 *µ*m, compared with less than one dimer at equilibrium (fig. 2B). The correlation decreases at the highest occupancy, where the lattice saturates in the KI state. Motors therefore form and enlarge domains, increasing the lattice state time correlation (fig. 2C). The typical lifetime of a domain of length *L* is ≈ *L/*(2*aD*), sufficient time for additional motors to extend the domain. The KI fraction thus falls off slowly with distance from a motor once the occupancy ≳ 10^−4^ (fig. 2D). Each motor thus interacts with the lattice state that earlier motors created.

To characterize the nonequilibrium interaction between motors, for each motor we measured *M*_*p*_, the number of other motors that visited any site on the same ring of 13 dimers in the previous 400 s. This time was chosen because for our parameters it is the typical time for a domain of about the 1 *µ*m correlation length (130 rings) to close. The velocity and unbinding rate of a motor depend on *M*_*p*_ through a single curve at every occupancy (fig. 3A, B). There is little effect for small *M*_*p*_, but for these parameters the velocity and unbinding rate fall between *M*_*p*_ ≈ 30 and 70.

**FIG 3.**
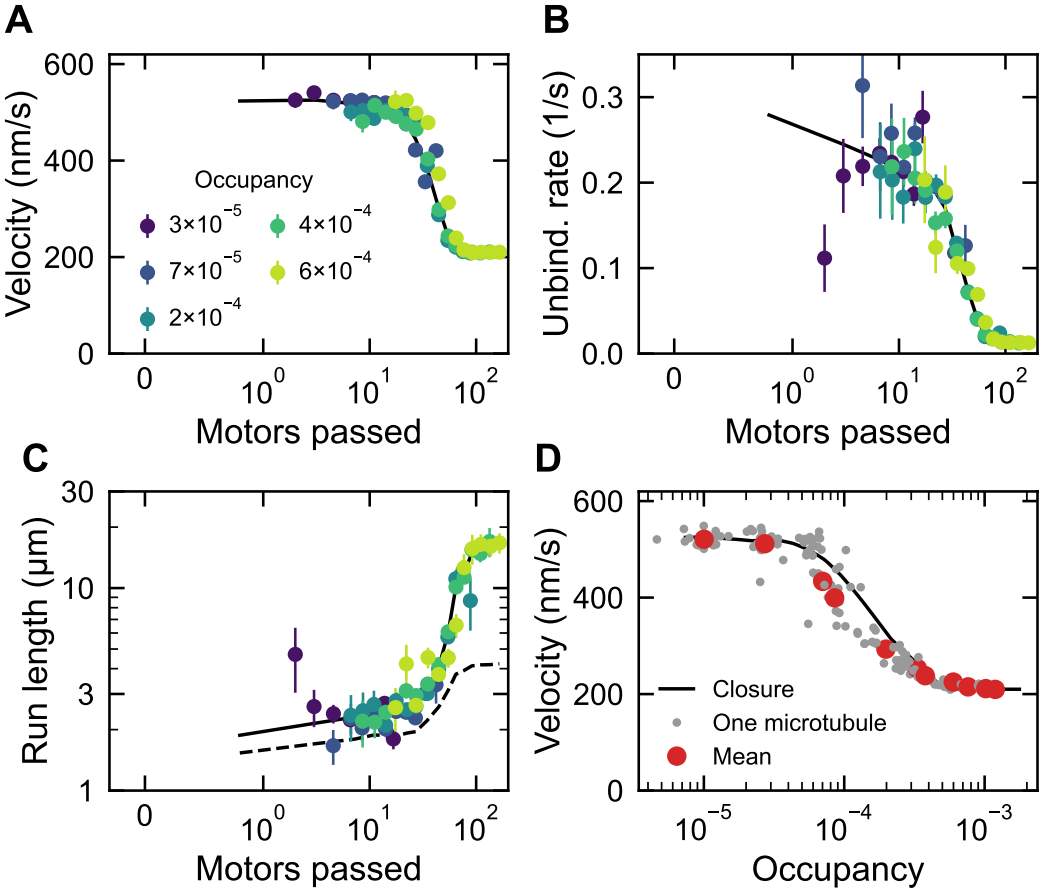
Interaction between motors. Velocity (A), unbinding rate (B), and run length (C) of a motor as a function of *M*_*p*_, the number of other motors that passed the same ring of the lattice in the previous 400 s. Measurements in A and B omit the last 205 nm before the plus end. Run length *ℓ*(*M*_*p*_) is velocity divided by unbinding rate. Solid lines are smoothed averages of all data points. In C, dashed line, is mean run length. (D) Velocity as a function of motor occupancy and the self-consistent solution.

We can use this response to estimate lattice switching self-consistently. Motors bind to a ring at rate *nk*_on_*c*, where *n* is the number of accessible protofilaments. Each motor travels over *ℓ*(*M*_*p*_) rings, its run length on a lattice with history *M*_*p*_. The run length increases with *M*_*p*_ because motors unbind more slowly at large *M*_*p*_ (fig. 3C); each motor that stays longer passes more rings and raises *M*_*p*_ for the motors that follow. If the lattice state is persistent for a memory time *τ*, at steady state

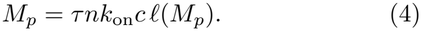

Using *τ* = 400 s and *ℓ*(*M*_*p*_) measured from simulations, the solution for *M*_*p*_ and the velocity measured at that *M*_*p*_ (fig. 3A) estimate the mean velocity within ~ 15% (fig. 3D).

To verify that motor movement is needed for this interaction, we simulated “broken” motors that cannot step but have the same head energy and the 3 s bound lifetime of a single stepping motor. At an occupancy of about 2 × 10^−4^ the KI fraction is 0.01 for broken motors and 0.14 for stepping motors, and at about 10^−3^ the corresponding values are 0.16 and 0.66. Half of the lattice switches at an occupancy of about 2 ×10^−3^ for broken motors, compared to about 6 × 10^−4^ for stepping motors. A broken motor switches only the site under it, which switches back after unbinding, while a stepping motor switches sites along its run.

We then asked whether previously measured changes to kinesin-4 motility at low concentration^55^ could be mediated by lattice switching. On GMPCPP microtubules stabilized with taxol, increasing the bulk kinesin-4 motor concentration from 20 to 420 pM increased run length by a factor of 3, lifetime by a factor of 10, and speed by a factor of 2^55^. We simulated each concentration on a 10.25 *µ*m-long microtubule started in the expanded state, and measured motor motility and lattice state from 60 to 305 s (Appendix C). The parameters were those of figs. 1 to 3, except that *s* = −0.0005, Δ*G*_*DP*_ = 4.4*k*_*B*_*T*, and *k*_off,1_ = 3.84/s were found to give the best comparison to the kinesin-4 data (Appendix B). Domains formed and grew qualitatively similarly for both parameter sets. The model captures the size and direction of the motility changes observed experimentally (fig. 4A-C), and the fraction of the lattice in the KI state increases with motor concentration (fig. 4D). The dynamics of the lattice show that at low concentration there are few KI domains, while at higher concentration much of the lattice switches (fig. 4E). At 50 to 120 pM the lattice is still switching during the measurement, so the motility at intermediate concentration reflects a transient in the lattice switching.

**FIG 4.**
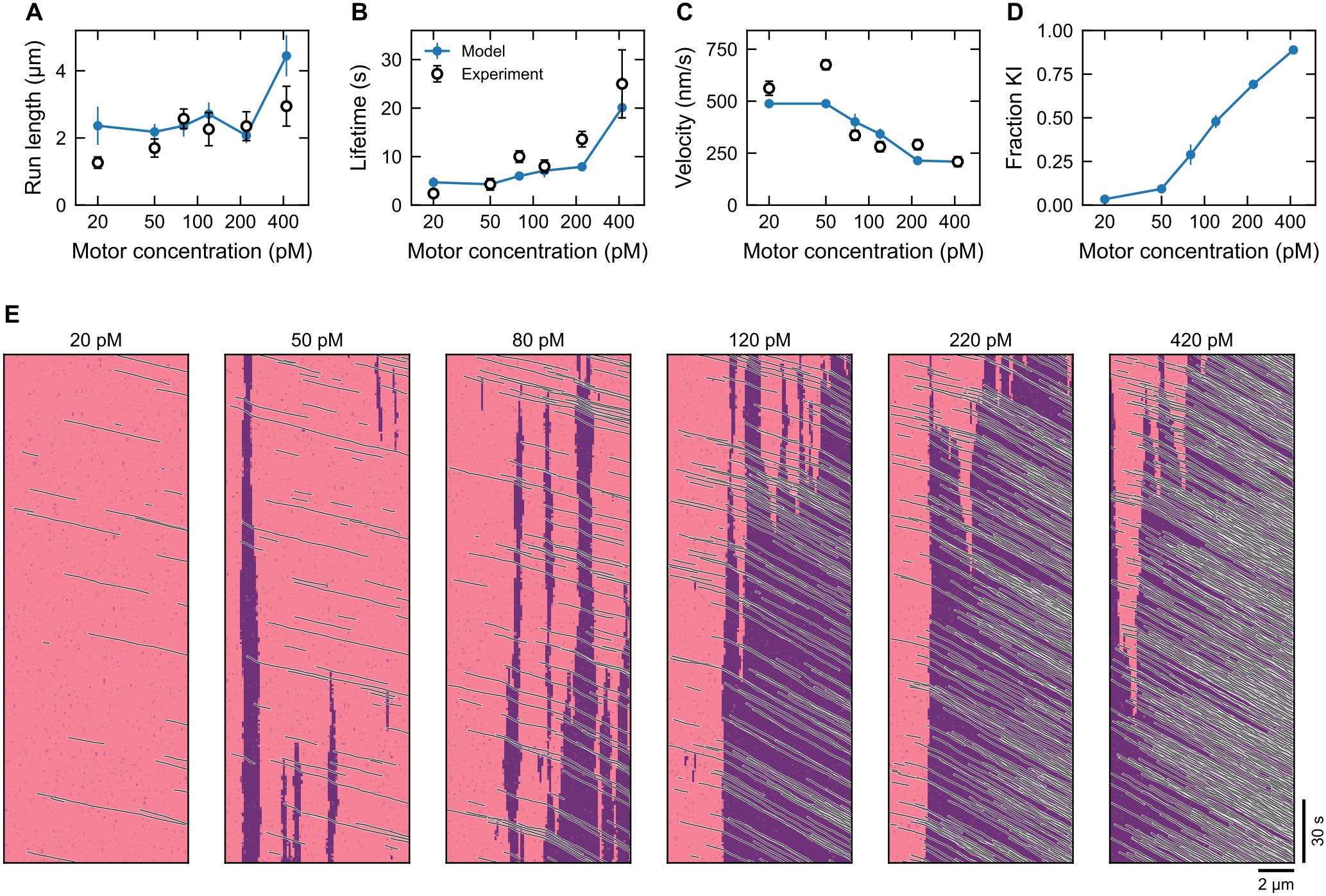
Kif4A motility as a function of concentration. (A) Run length, (B) lifetime, and (C) velocity in the model and the experiments of Wijeratne et al.^55^, with the runs read between 60 and 305 s. Model error bars, standard deviation over 200 bootstrap resamples of the 5 simulated microtubules and of the runs on each. (D) Fraction of the lattice in the KI state, averaged over the same window; error bars, standard error over 5 simulated microtubules. (E) Kymographs of the lattice state from 60 to 300 s at each concentration, one simulated microtubule each. KI, purple; expanded, pink; black lines, trajectories of all bound motors. Time runs down and the plus end is on the right.

Our results show that active particles can switch a substrate of coupled bistable units, and that the persistent substrate state makes them interact far beyond the equilibrium correlation length. For a passive substrate at equilibrium, the correlation length of the lattice and the distance over which particles interact are the same. By contrast, for motors that switch the lattice the interaction distance is their run length, which can be orders of magnitude larger than the lattice subunit size. The timescale of motor interactions is the lifetime of a domain, *L/*(2*aD*), which is minutes for our parameters and grows as 1*/* |*s*| as the two lattice states approach the same free energy. The interaction propagates forward in time, from earlier motors to later ones. The micron range of the interaction between kinesin-1 beads^53,54^ and the 8 *µ*m range inferred for kinesin-4^55^ are consistent with this picture, in which the range comes from the motor run length and the domain lifetime. Because the lattice at intermediate concentration is still switching, the model predicts that the motility measured there depends on the time since motors were added.

The motor interaction has positive feedback because motors on the KI lattice unbind more slowly and have larger run length, so they pass more rings and switch more of the lattice. The self-consistent condition for the lattice history then gives the concentration at which the lattice switches, despite the absence of direct motor attraction in the model. This distinguishes our model from conformational spread, in which ligands that bind at equilibrium switch a coupled array^15–17^. It also differs from a trail on a passive substrate, because the substrate has intrinsic dynamics.

Our model thus describes how a microtubule records its recent motor traffic in the lattice state, and motors read the lattice memory. Other proteins and drugs that select a lattice state^31–34,40,45,48,68^ would write to and read the same record, so molecules that never directly physically interact could cooperate or compete through the lattice. Recent work has shown that motors also change the microtubule by a different mechanism, the loss and exchange of tubulin dimers along the shaft^69–72^. In our model no dimers leave or enter the lattice, and motors change only the conformation of the dimers. In future work, it would be of interest to further model how tubulin nucleotide state, isotypes, modifications, and mechanical tension change the lattice^41,43,44,49,73–78^. These enter the model through the tilt, which sets how long the lattice memory lasts. More generally, any filament with subunits that switch between coupled conformations is a substrate on which driven particles can interact at a distance and with memory.

## ACKNOWLEDGMENTS

We thank Andrew Berger, Jeffrey Moore, Scott Forth, and Radhika Subramanian for useful discussions. This work was supported by NSF grant 2540468 and Alfred P. Sloan Foundation grant G-2026-79550. This work utilized the Alpine high performance computing resource at the University of Colorado Boulder. Alpine is jointly funded by the University of Colorado Boulder, the University of Colorado Anschutz, Colorado State University, and the National Science Foundation (awards 2201538 and 2322260).

## Appendix A: Motor model

A motor has two heads, and each occupies one site when bound. The motor mechanochemical cycle is a sequence of coupled transitions of binding and ATP hydrolysis. A motor binds from solution with one head in the ADP state, then releases ADP and becomes empty. The empty head binds ATP from solution and hydrolyzes it to ADP-Pi. The head with ADP-Pi is weakly bound, so the motor can unbind, or its tethered head can bind the next site toward the plus end. Release of the rear head then completes a step. If the next site is occupied, the motor waits with one head bound until the site is free or the motor unbinds. Motors bind from solution on *n*_open_ neighboring protofilaments at the rate *ck*_on_ per site, where *c* is the bulk motor concentration. Motors move only on the protofilament they bind.

The energy of a bound head is 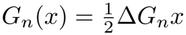, where *n* is E for the empty head, T for the ATP-bound head, and DP for the ADP-Pi head when it is the only bound head. A motor with one head bound at site *i* has energy *V* = *G*_*n*_(*x*_*i*_). With two heads bound and the rear head at site *i* and the front head at site *i* + 1,

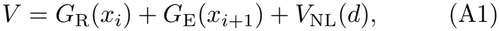

where the rear head has energy *G*_R_(*x*) and the neck linker is modeled as a spring,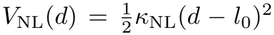. The heads sit at the centers of neighboring dimers, and the length of a dimer changes by Δ*ℓ* between *x* = −1 and *x* = 1, so the head spacing is 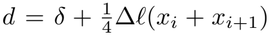, where *δ* is the dimer length.

A transition that changes the motor energy by Δ*V* has its rate multiplied by 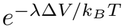, with a separate weighting factor *λ* for each transition. We choose *λ* = 0 for binding from solution, ATP binding, hydrolysis, and tethered head binding, which have constant rates, and *λ* = 1 for the two unbinding steps. With energy in units of *k*_*B*_*T*, a motor with one head bound then unbinds at the rate 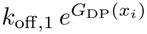, and the rear head of a motor with two heads bound is released at rate 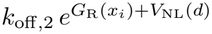. While individual binding transitions obey detailed balance, the cycle as a whole does not due to the coupling to the ATP hydrolysis cycle. A head in state *n* adds the force 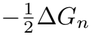 to its site. Motor events are simulated by kinetic Monte Carlo as in previous work^55,62,63^.

## Appendix B: Parameters

The model parameters fall into four groups (table I): constrained or estimated from previous work, chosen, estimated from kinesin-4 Kif4A motility, and varied in the present study.

**TABLE 1.** Model parameters. Conformation-dependent rates are given at *x* = 0.

|  | Value | Source |
|---|---|---|
| Constrained or estimated from previous work |  |  |
| *δ* | 8.2 nm | Average tubulin dimer length |
| Δ*ℓ* | 0.079 nm | Dimer rise with and without kinesin<sup>26</sup> |
| *n*<sub>open</sub> | 8 (13 in figs. 2 and 3) | Accessible protofilaments in surface-bound micro-tubule |
| Hop time | 0.035 s | Estimated from lattice compaction after kinesin washout<sup>33</sup> |
| Δ*G*<sub>E</sub>, Δ*G*<sub>T</sub> | 14 *k<sub>B</sub>T* | Estimated based on previous work<sup>35</sup>; see text |
| *k*<sub>on</sub> | 5.86 × 10<sup>−4</sup> nM<sup>−1</sup>s<sup>−1</sup> | Estimated from binding events in kymographs<sup>55</sup> |
| *k*<sub>ATP</sub> | 5000 s<sup>−1</sup> | Previous models<sup>55,62</sup> |
| *k*<sub>on</sub>*c*<sub>eff</sub> | 1440 s<sup>−1</sup> | Previous models<sup>55,62</sup> |
| *κ*<sub>NL</sub> | 37 pN/nm | Previous model<sup>61</sup> |
| *d* − *l*<sub>0</sub> | 0.70 nm on the expanded lattice | Neck-linker tension of 26 pN<sup>61,62</sup> |
| Chosen |  |  |
| *b* | 3 *k<sub>B</sub>T* | Determines hop time |
| *k*<sub>lon</sub> | 0.4 *k<sub>B</sub>T* | Above the lower bound estimated from previous work<sup>49</sup>; see text |
| *k*<sub>lat</sub> | 1.6 *k<sub>B</sub>T* | Within the range estimated from previous work<sup>79</sup>; see text |
| *k*<sub>hydro</sub> | 1000 s<sup>−1</sup> | Faster than rear head release |
| Estimated from Kif4A motility |  |  |
| *k*<sub>off,2</sub> | 273 s<sup>−1</sup> | Velocity at 20 pM<sup>55</sup> |
| *k*<sub>off,1</sub> | 5.18 s<sup>−1</sup> (figs. 1 to 3), 3.84 s<sup>−1</sup> (fig. 4) | Run length at 20 pM<sup>55</sup> |
| Δ*G*<sub>R</sub> | 8 *k<sub>B</sub>T* | Velocity at 420 pM<sup>55</sup> |
| Varied |  |  |
| *s* | −0.002 *k<sub>B</sub>T* (figs. 1 to 3), −0.0005 *k<sub>B</sub>T* (fig. 4) |  |
| Δ*G*<sub>DP</sub> | 3.8 *k<sub>B</sub>T* (figs. 1 to 3), 4.4 *k<sub>B</sub>T* (fig. 4) |  |

### From previous work

The dimer length is *δ* = 8.2 nm. The change in dimer length between the expanded and KI states, Δ*ℓ*= 0.079 nm, is the difference between the dimer rise of 83.95 Å in GMPCPP microtubules and 83.16 Å in GMPCPP microtubules with bound kinesin 1^26^. Microtubules in the experiments of Wijeratne et al.^55^ are bound to a surface, so we take 8 of the 13 protofilaments as open to binding, *n*_open_ = 8. In figs. 2 and 3 motors bind on all 13 protofilaments. The hop time is from the decay of the high-affinity state of GDP microtubules after kinesin washout, 2.1 ± 1.1 min^33^. We model this decay as the return of a 10 *µ*m lattice to its starting state by domain walls that move in from its two ends. For tilts of the GDP lattice of 0.03 to 0.08 *k*_*B*_*T* this gives a hop time of 0.035 to 0.09 s, and we use 0.035 s. For the empty and ATP heads we take Δ*G*_E_ = Δ*G*_T_ = 14 *k*_*B*_*T*, close to the binding free energy of a kinesin-1 head. We estimate this free energy from measured dissociation constants as Δ*G*_bind_ = ln(*c*_0_*/K*_d_) in units of *k*_*B*_*T*, with the standard concentration *c*_0_ = 1 M. Nakata et al.^35^ fitted *K*_d_ = 250 nM on GMPCPP lattices and 930 nM on GDP lattices for the monomeric KIF5C motor domain in 2 mM AMPPNP. These give Δ*G*_bind_ = 15.2 and 13.9 *k*_*B*_*T*. The estimate depends on the choice of *c*_0_: a factor of 10 in *c*_0_ changes it by 2.3 *k*_*B*_*T*. The binding rate from solution is from counts of binding events in the kymographs of Wijeratne et al.^55^, about 0.6 per *µ*m per s per nM, which is constant with concentration within a factor of 2. With *n*_open_ = 8, 0.57 events per *µ*m per s per nM gives *k*_on_ = 5.86× 10^−4^ nM^−1^s^−1^ per site. The rates of ATP binding, *k*_ATP_, and of tethered head binding, *k*_on_*c*_eff_, are those of previous models^55,62^. The neck-linker stiffness *κ*_NL_ is 37 pN/nm^61^. The neck-linker tension of 26 pN in previous models^61,62^ multiplies rear head release by 9, which is a spring energy of 2.2 *k*_*B*_*T* and a stretch of *d* − *l*_0_ = 0.70 nm. We assign this stretch to the expanded lattice.

### Chosen

The barrier and the couplings have not been measured. We use *b* = 3 *k*_*B*_*T*. For the couplings we chose model values with reference to two estimates. In the recent 1D Ising model of the microtubule lattice, a wall between cross-sections has energy penalty 2*J*, and the comparison to data estimated *J* ≥ 3 *k*_*B*_*T* ^49^. In our model, a wall across one ring of the lattice breaks 13 longitudinal bonds, each of energy 2*k*_lon_, so *k*_lon_ = *J/*13 ≥ 0.23 *k*_*B*_*T*. All-atom molecular dynamics with umbrella sampling was used to compute the free energy of two laterally bound protofilaments as a function of the dimer rise of each, which found that a mismatch in dimer rise gives an energy penalty of 4.0 ± 1.6 *k*_*B*_*T* per dimer^79^. In our model this corresponds to *k*_lat_ = 1.2 to 2.8 *k*_*B*_*T* if the mismatch spans the separation of the two wells. We use *k*_lon_ = 0.4 *k*_*B*_*T* and *k*_lat_ = 4*k*_lon_ = 1.6 *k*_*B*_*T*, within both estimates. At this ratio the lattice orders above *k*_lon_ = 0.27 *k*_*B*_*T*, so a domain has walls that span the 13 protofilaments. We take the hydrolysis rate *k*_hydro_ = 1000 s^−1^, so that rear head release is the slowest step of the cycle and the velocity follows the lattice state.

*Estimated from Kif4A motility:* The Kif4A speed at 20 pM is 562 nm/s, which constrains the rate of rear head release, *k*_off,2_. The run length at 20 pM is 1.27 *µ*m, which constrains the unbinding rate with one head bound, *k*_off,1_.

The speed at 420 pM is 209 nm/s, which controls how much slower rear head release is on the KI lattice and thus Δ*G*_R_.

### Varied

The tilt *s* and Δ*G*_DP_ were varied to match the motility between 20 and 420 pM. The tilt favors the expanded state because microtubules without motors stay expanded, and it determines how fast a domain closes without motors. The energy Δ*G*_DP_ controls how much longer a motor with one head bound stays on KI sites than on expanded sites. When Δ*G*_DP_ was changed, *k*_off,1_ was changed with it to keep the unbinding rate at *x* = 1 constant. Figs. 1 to 3 use *s* = −0.002 *k*_*B*_*T* and Δ*G*_DP_ = 3.8 *k*_*B*_*T*, and fig. 4 uses *s* = −0.0005 *k*_*B*_*T* and Δ*G*_DP_ = 4.4 *k*_*B*_*T*.

## Appendix C: Domain wall speed and comparison with kinesin-4 motility

We measured the domain wall speed *v* and diffusion coefficient *D* in simulations of a single wall with no motors at tilts from −0.002 to −0.03, with 20 repeats of 5,000 hop times at each tilt. The speed was the mean displacement of the wall over windows of 100 hop times and *D* was computed from the variance of the displacement. The variance gave *D* = 0.12 to 0.13 rings^2^/hop, and *v/a* = 0.12 rings^2^/hop at the three largest tilts (fig. 2A).

To measure how motors move the walls, we tracked the walls of domains more than 10 rings wide in simulations with motors and counted the motors that moved out of each domain through its plus-end wall. The plus-end wall advanced 2.3 to 3.0 rings per motor that left.

We measured the runs of simulated motors similar to experimental measurements^55^. Each simulation had a single concentration of identical motors, from 20 to 420 pM, on a 10.25 *µ*m microtubule that started in the expanded state. We read the runs in a window of 245 s, the length of the experimental kymographs, from 60 to 305 s. A motor event was counted if the motor bound and unbound inside the window. As in the experiments, runs with a pause of 2 s or more and runs that reached the plus end were omitted. The velocity at each concentration was the peak of a Gaussian fit to the distribution of run velocities, and the run length and lifetime were from exponential fits to their histograms, as in previous work^55^. At 50 to 120 pM the simulated lattice was still switching in this window, so the comparison is of a transient that starts from the expanded lattice, not of a steady state.

To compare a parameter set with the data we used 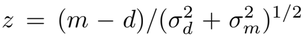 for each of the run length, lifetime, and velocity at each concentration, where *m* and *d* are the model and data values, *σ*_*d*_ is the standard error of the data, and *σ*_*m*_ is the standard error of the model over repeated runs. The score of a set was the root mean square of *z*. The velocity at 50 pM was left out of the score. The score also included the binding rate from solution, compared with the count of binding events in the kymographs of Wijeratne et al.^55^, with a factor of 2 counted as one unit.

## Notes

### Competing Interest Statement

The authors have declared no competing interest.

